# GBS Typing Pipeline: Scalable, Portable Genomic Analysis for *Streptococcus agalactiae* Surveillance

**DOI:** 10.64898/2026.12.04.771238

**Authors:** Liz Ka Lap Tsang, Harry C. H. Hung, Nida Javaid, Zhengning (Max) Choong, Uzma Basit Khan, Victoria Dyster, Rowan Wincote, Freya Sambell, Merijn W. Bijlsma, Owen B. Spiller, Kirsty Le Doare, Stephen D Bentley, Stephanie W Lo, Dorota Jamrozy

## Abstract

**Background:** *Streptococcus agalactiae* (Group B *Streptococcus*, GBS) is one of the leading causes of neonatal sepsis and meningitis worldwide and is increasingly recognised as an important pathogen in adults, underscoring the need for global genomic surveillance. The imminent introduction of a vaccine marks a critical turning point in disease prevention. Whole-genome sequencing (WGS) has already proven to be a powerful tool for pathogen surveillance offering high-resolution insights into transmission, evolution, and response to clinical interventions. With vaccines on the horizon, genomic surveillance of GBS remains limited by the lack of standardised, scalable pipelines that integrate quality control, species validation, and typing analyses. The GBS Typing Pipeline addresses this gap by enabling reproducible, large-scale analysis of GBS genomic data. Its portability and user-friendly design facilitate adoption in public health and clinical laboratories, strengthening global capacity to monitor GBS epidemiology before and after vaccine introduction.

We present a portable and scalable GBS Typing Pipeline for genome data analysis. The pipeline integrates modular quality control with species-specific typing modules for *in silico* serotyping, virulence markers including protein vaccine antigens detection, multilocus sequence typing, and inferred antimicrobial resistance for six antibiotics based on the presence or absence of known resistance determinants, including profiling of the penicillin-binding proteins, using Nextflow version 25.10.4.

**Methods:** We evaluated the pipeline using 24,784 GBS genomes from the Juno study, comparing its outputs with available phenotypic serotyping and antimicrobial susceptibility data. Runtime was assessed using a randomly selected subset of 500 genomes across three computational platforms.

**Results:** Phenotypic serotype data were available for 2,139 isolates, of which 2,030 were eligible for comparison after QC filtering and exclusion of non-comparable results. Serotype concordance was 92.3% (n = 1,873/2,030). Concordance between genotypic resistance predictions and phenotypic susceptibility results ranged from 89.4% to 99.1% across six antibiotics among 914 isolates. Processing 500 genomes required 1 h 56 min on a high-performance computing cluster, 15 h on an Apple M1 macOS platform and 21 h 32 min on a 16-core OpenStack instance.

**Conclusion:** The GBS Typing Pipeline provides a portable, scalable and containerised framework for genomic surveillance, that is well suited to large-scale datasets and serves as a model for adapting modular workflows to other bacterial pathogens.

## Background

Whole-genome sequencing (WGS) has revolutionised the studies of microbial pathogens, offering high resolution for understanding evolution, transmission, vaccine evasion and antimicrobial resistance (AMR) (1). The imminent introduction of Group B *Streptococcus* (GBS) vaccines calls for effective and efficient tools to monitor vaccine impact at both national and global scales. As licensure is expected to rely on serological correlates of protection rather than direct clinical endpoint data, robust post-licensure (phase IV) surveillance will be required to assess real-world vaccine effectiveness. (2).

The Juno project (3), which has sequenced over 10,000 GBS genomes (ENA project accession PRJEB34470), defined the global population structure of GBS and provided baseline data prior to vaccination, including representation from regions with high disease burden, such as low- and middle-income countries. Despite the growing volume of genomic data, a scalable analysis tool for GBS WGS data remains unavailable. The current availability of bioinformatic tools for GBS-specific genomic analysis is limited, with no single tool providing an integrated analysis of all key genotypic markers alongside prior quality control and data filtering. Instead, GBS WGS analyses typically involve a combination of sequential steps using several available resources for *in silico* typing (4,5).

Most of these tools are command-line based and require substantial bioinformatics expertise from users. Furthermore, case studies of GBS WGS analysis have highlighted recurrent issues, including incomplete AMR detection, low-quality assembly leading to missed typing results, and the need for manual integration of outputs from disparate tools (4,6,7). Without a streamlined, end-to-end pipeline, significant barriers remain to implementing GBS genome data analysis in surveillance.

Several resources illustrate both progress and limitations. Command-line tools such as SRST2 (8) and ARIBA (9), paired with databases PubMLST (10) and ARG-ANNOT/ResFinder (11,12), support sequence-based typing and AMR profiling but require specific bioinformatics expertise. Bactopia (13) offers a general framework for bacterial genomics, but its complexity and lack of GBS-specific integration reduce accessibility. In contrast, Pathogenwatch (14) is a user-friendly, web-based platform that eliminates the need for local computational resources, yet its reliance on a stable internet connection for large data uploads can be a significant barrier in resource-constrained settings. These limitations highlight a critical gap: there is no single, unified standardised, and broadly accessible pipeline that integrates rigorous quality control with species-specific typing for GBS whilst also being scalable and reproducible.

To address this, we developed the GBS Typing Pipeline: a portable, scalable, reproducible containerised Nextflow (15) workflow that integrates rigorous quality control steps and GBS-specific typing modules (serotype, MLST, surface protein typing and AMR determinant detection including PBP allele profiling), producing a standardised per-sample and cohort-level outputs. The design adapts proven architectural principles from the GPS Pipeline (16) by the Global Pneumococcal Sequencing Project (GPS), and the Sanger Institute GBS Typer (17), which uses reference databases developed by the U.S. Centers for Disease Control and Prevention (CDC) for genome-based GBS typing (18). This demonstrates how a modular framework can be reused for another bacterial species to support a streamlined surveillance pipeline that accelerates time-to-insight in public and global health.

## Methods

### Pipeline overview and design rationale

The GBS Typing Pipeline is implemented in Nextflow Domain-Specific Language 2 (DSL2), with all analytical steps executed within containerised environments, using Docker (19) by default; Singularity (20) as an alternative, to guarantee portability and reproducibility across local workstations, HPC clusters (e.g. LSF-based systems), and cloud platforms. The workflow of the pipeline is summarised in Figure 1. **Input** of the GBS Typing Pipeline is Illumina paired-end FASTQ files and it **outputs** (i) a tabular summary report (summary.csv) of QC and species-typing results suitable for downstream surveillance analyses, including visualisation on Microreact (21), (ii) per-sample QC metric report (qc.csv), (iii) nucleotide sequences of novel MLST and *pbp* alleles sequences, and (iv) per-sample assemblies.

**Figure 1.**
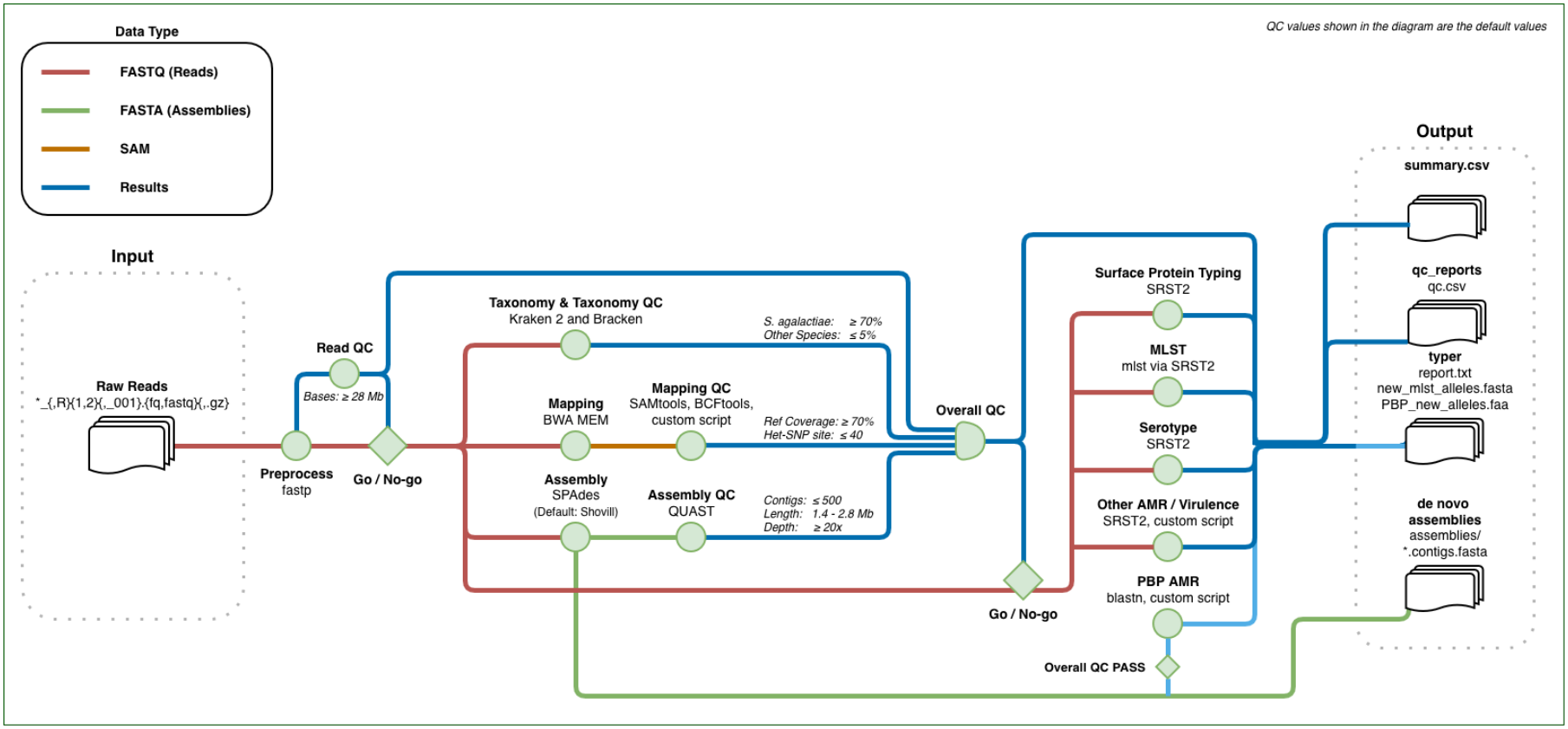
Workflow of the GBS Typing Pipeline. Once initiated with a directory containing input FASTQ files, the GBS Typing Pipeline automatically detects and processes all samples. Each dataset is first subjected to a series of quality control (QC) modules, including read quality assessment, taxonomic classification, mapping, and assembly evaluation, which together determine the overall QC status of the sample. Only genomes passing Overall QC proceed to in silico typing, which includes serotyping, multilocus sequence typing (MLST), antimicrobial resistance determinant detection, surface protein profiling, and optional PBP allele typing. The pipeline outputs a single summary file (summary.csv) collating QC and typing results for all samples, sample QC alone (qc.csv), sequence files for new MLST and PBP alleles, and de novo assemblies.

### Read Quality Control

The FASTQ input is verified prior to analysis. Corrupted or truncated files are flagged and excluded with error messages (e.g.,READ_ONE_CORRUPTED). Intact read pairs proceed to quality improvement with fastp v0.24.1 (22), which performs adapter/quality trimming. Samples are required to meet a minimum total base count of 28 megabase pairs (Mbps) to ensure sufficient reads for reliable downstream typing.

### Taxonomy Quality Control: Kraken2 classification and Bracken abundance estimation

Species confirmation and contamination screening is performed using Kraken2 (v2.1.5, MiniKraken2 8 GB database) (23) with Bracken (v3.1) (24) for abundance re-estimation. Kraken2 rapidly classifies reads by k-mer matching but often assigning k-mers that are shared across multiple taxa at higher taxonomic ranks (e.g. genus level). This observation is particularly obvious for GBS. Bracken (Bayesian Re-estimation of Abundance with Kraken) improves accuracy by re-assigning ambiguous reads from genus level to species level. Testing 10 GBS and 10 non-GBS genomes, the combined Kraken2-Bracken approach provided more reliable species identification than Kraken2 alone (Supplementary Figure S1).

The distribution of species-level read assignments estimated by Kraken2 and refined using Bracken across all 24,784 genomes is shown in Supplementary Figure S2. Kraken2 GBS abundance estimates showed a bimodal distribution, while Bracken estimates were tightly concentrated at high abundance (>90%). The low-abundance tail observed in Kraken2 was consistent with mixed or non-GBS content, and therefore a 70% threshold was selected as a conservative cutoff for GBS identification. Taxonomy QC required *S. agalactiae* relative abundance of at least 70% and the most abundant non-*S. agalactiae* species account for no more than 5%.

### Mapping Quality Control: coverage and heterozygous single nucleotide polymorphism (SNP) purity checks

To detect mixed cultures, reads are aligned to the *S. agalactiae* NEM316 reference genome (GenBank accession no. CP129876.1) using BWA-MEM v0.7.19 (25), with sorting and variant calling via SAMtools/BCFtools (26). Samples are required to achieve ≥70% reference coverage and fewer than 40 heterozygous SNPs (Het-SNPs). Het-SNPs within 50 bp of each other are counted as a single event to avoid clustered artefacts. Elevated het-SNP count is a sensitive indicator of a single sample containing more than one GBS strain.

### De novo assembly and its Quality Control

Assemblies are generated with Shovill v1.1.0; SPAdesbased (27) and assessed using QUASTv5.2.0 (28). Assembly quality is assessed based on total assembly length (1.4 - 2.8 Mb) and contiguity (≤500 contigs), consistent with the expected genome size of *Streptococcus agalactiae*. In addition, a minimum average read depth of >20X is implemented to support reliable assembly and downstream typing. These criteria exclude fragmented, low-coverage, or contaminated genomes that could confound *in silico* analyses.

Genomes that pass all component checks are assigned to the Overall QC pass category and proceed to *in silico* typing, whereas QC-failed genomes are excluded from downstream analyses.

### GBS-specific typing modules

#### Rationale for SRST2 and module cohesion

*In silico* serotyping, MLST, surface protein typing, and detection of AMR determinants are carried out by SRST2 (8) that integrates with curated GBS-specific databases. SRST2 was developed for Illumina short reads, using a direct mapping approach to detect presence and absence of targeted genes and allelic difference without requiring assembly. In this pipeline, SRST2 outputs are further harmonised by wrapper scripts to generate standardised CSV summaries for downstream analysis and reporting.

##### Serotyping

*In silico* serotype typing is performed against the GBS-SBG database (Group B Streptococcus Serotyping by Genome Sequencing) (29) which includes all 10 known serotypes (Ia, Ib, II-IX) in GBS. The serotype is assigned based on the highest coverage and sequence identity of the matched serotypes in the database.

##### MLST

The PubMLST database for GBS (https://pubmlst.org/organisms/streptococcus-agalactiae) is retrieved automatically using the getmlst.py utility included in SRST2. The module downloads the most recent version of theMLST scheme. SRST2 maps sequencing reads to the seven housekeeping gene loci and outputs the allele for each locus. New allelic sequences supported by at least 10x sequence depth are output as novel allele, and its corresponding sequence (.fasta) are included in the output.

##### Antimicrobial resistance (AMR) typing and resistance locus alignments

AMR profiling combines a CDC-developed GBS-specific resistance gene set (18) with broader reference databases such as ResFinder (12) and ARG-ANNOT (11). Outputs provide presence/absence of resistance genes and SNPs.

##### Surface protein typing

Surface antigen profiling is performed against a curated GBS surface protein reference database (GBS_Surface_Gene-DB_Final.fasta) (30), comprising genes encoding the hypervirulent adhesin (*hvgA*), serine-rich repeat proteins (*srr1, srr2*), alpha protein family members (*alpha, rib, alp1, alp2/3*), and pilus islands (PI1, PI2A, PI2B). Full sequence identifiers, accession numbers, and locus tags for all reference sequences are provided in Supplementary Data 3.

Gene presence is defined by sequence matches achieving ≥90% coverage and ≥90% nucleotide identity, with a minimum read depth of 10. These thresholds are aligned with defaults in short-read gene detection pipelines such as SRST2 (90% coverage and 90% identity) and are similar to previously published GBS genomic analyses by the US CDC that applied identity thresholds of 95% for gene detection (7). The ≥90% identity threshold allows detection of sequence variants of the same gene, while the ≥90% coverage and read depth requirements reduce false-positive calls from partial or weakly supported matches.

##### PBP allele typing

PBP allele typing is performed on genome assemblies to identify alleles of *pbp1A*, *pbp2B*, and *pbp2X*, which are associated with susceptibility to *β-*lactam antibiotics in *Streptococcus agalactiae*. Assembled contigs are first indexed as a nucleotide BLAST database. A curated nucleotide reference of β-lactam-associated PBP gene sequences (GBS_bLactam_Ref.fasta) (31) is queried against each assembly using BLASTN to identify PBP loci. Candidate hits are retained if they meet ≥50% coverage and ≥50% nucleotide identity. Putative PBP loci are extracted from the assemblies, translated into amino acid sequences, and subsequently compared against curated PBP allele databases specific to PBP1A, PBP2B, and PBP2X using BLASTP. These databases comprise previously characterised PBP alleles associated with reduced *β*-lactam susceptibility in *S. agalactiae* (31). Exact matches to known alleles are reported in output files with contig identifiers and genomic coordinates. Sequences without an exact match are classified as novel alleles, and their translated amino acid sequences are output in FASTA format for downstream review and curation.

##### Configuration, containerisation, and execution profiles

The pipeline is fully containerised, with all analytical steps executed in controlled environments to ensure reproducibility and portability. Community-maintained Docker images from State Public Health Lab Bioinformatics (StaPH-B) (32) were used for core analyses that are generic for different pathogens, incorporating widely adopted bioinformatics tools including fastp, Kraken2 and Bracken, BWA and SAMtools/BCFtools, and QUAST. These images provide stable, version-controlled environments that are widely validated in public health genomics workflows. GBS-specific typing modules are executed using a bespoke container image developed for the GBS Typer (quay.io/sangerpathogens/gbs-typer-sanger-nf) (17,33), which contains the dependencies required for serotyping, MLST, antimicrobial resistance determinant detection, surface protein profiling, and PBP allele typing.

All quality control thresholds are configurable by users via pipeline parameters, including criteria for species confirmation, mapping purity, assembly metrics, and module-specific requirements. Reference databases are parameterised, allowing explicit version pinning and straightforward upgrading. The pipeline is written with multiple execution profiles (Docker, Singularity, and LSF) supporting deployment on local workstations, HPC clusters, and cloud environments. After retrieving the required images and databases, the pipeline can run fully offline, supporting use in bandwidth-limited settings.

##### Reproducibility and portability

Each process runs inside a version-pinned container, thereby minimising host environment variability. Combined with Nextflow’s process dependency graph and execution profiles, this ensures that the workflow produces identical results across Linux, macOS (via Docker) and LSF-based HPC platforms (via Singularity), without requiring administrative privileges.

The GBS Typing Pipeline is lightweight, requiring only 6.4 MB of disk space for the codebase. The reference databases necessary for analysis are automatically retrieved and decompressed during the initial execution, occupying approximately 7.5 GB. The container images used to encapsulate analytical steps require ∼10 GB when deployed with Docker and ∼4.7 GB when deployed with Singularity. Taken together, the essential components required to initialise and run the pipeline occupy an estimated 22.2 GB of disk space.

## Results

### GBS typing pipeline performance

To evaluate the performance of the GBS Typing Pipeline, 500 QC-passed genomes were randomly selected from the Juno GBS database, and a subset of 100 genomes was subsequently randomly selected from these 500 to assess runtime scaling. Analyses were performed on two computational platforms: (i) a 16-core Ubuntu-based OpenStack instance with Intel Xeon Gold 6226R processors, and (ii) the LSF-based Farm22 HPC cluster at the Wellcome Sanger Institute, which operates on a heterogeneous set of Intel Xeon Gold and AMD EPYC processors. Processing of these 100 GBS genomes on the OpenStack instance required 4 h 16 min (2.56 min per genome), while the complete 500-genome dataset required 21 h 32 min (2.58 min per genome) on the same system. Runtime scaled approximately linearly with dataset size on the OpenStack platform (Figure 2), increasing from 100 (256 min) to 500 genomes (12,292 min). This corresponds to ∼99% scaling efficiency, indicating minimal workflow orchestration or scheduling overhead as dataset size increased fivefold. Higher throughput was observed on the Farm22 HPC cluster, where the 500-genome dataset completed in 1 h 56 min (0.23 min per genome). Separately, during batch processing of the full 24,784 genome collection, the shortest observed runtime for a 1,000-genome batch was 4 h 12 min (0.25 min per genome). These timings illustrate the throughput achievable on Farm22, although completion times depended on resource allocation and cluster availability.

**Figure 2.**
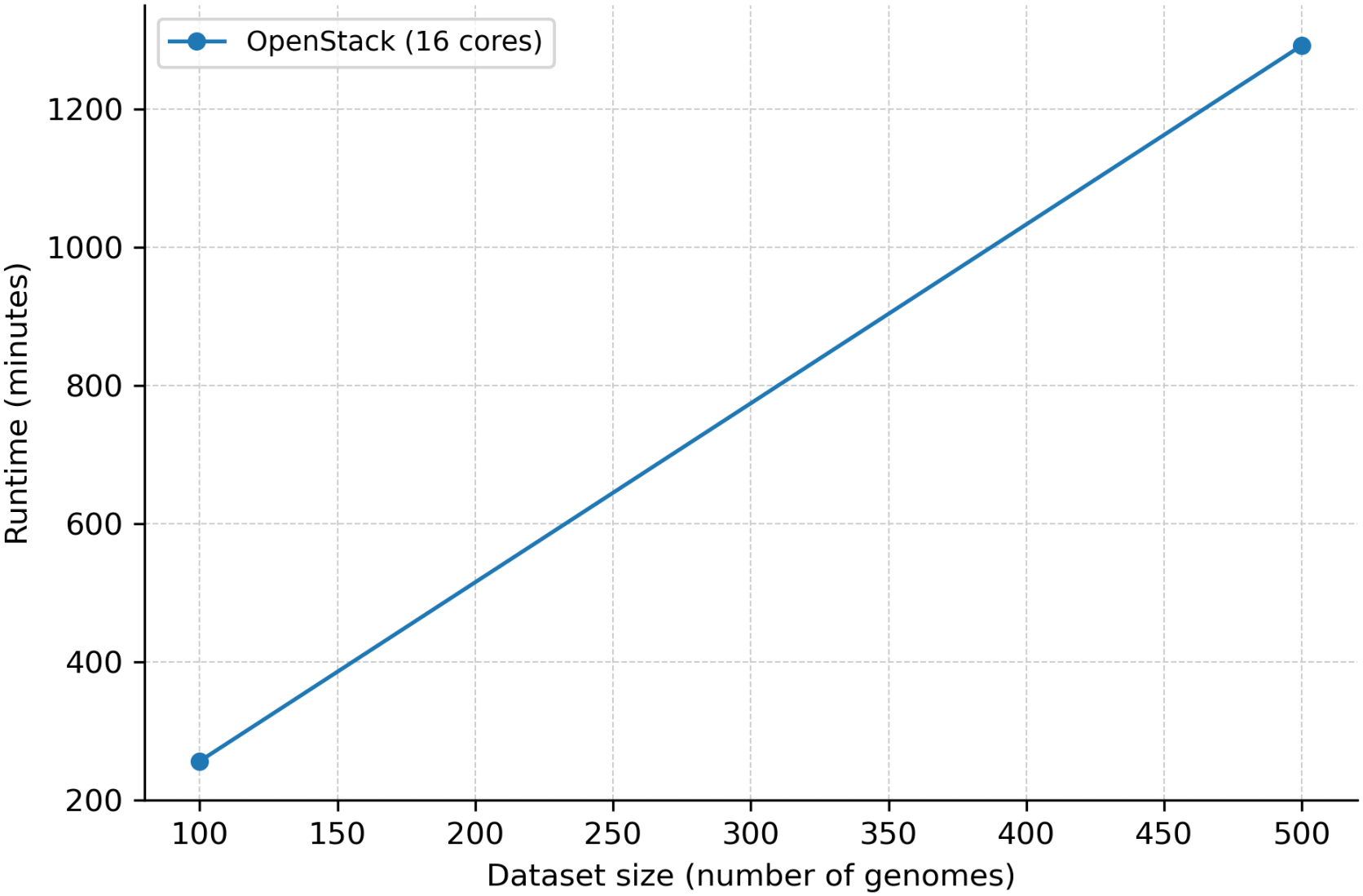
Runtime scaling of the GBS Typing Pipeline on OpenStack. The pipeline was evaluated on a 16-core OpenStack instance using two datasets: a subset of 100 randomly selected S. agalactiae genomes and a larger cohort of 500 genomes. Runtime scaled linearly with dataset size (2.56 minutes per genome for 100 genomes vs. 2.58 minutes per genome for 500 genomes), indicating high efficiency and negligible overhead when increasing the dataset size fivefold.

### GBS typing pipeline Validation

#### Quality control (QC)

A total of 24,784 *Streptococcus agalactiae* genomes were submitted to the GBS Typing Pipeline. Two isolates failed initial file validation because their read files were flagged as corrupted and were excluded from downstream analysis, leaving 24,782 genomes for QC assessment. Of these, 98.43% (n = 24,393/24,782) passed all QC modules, while 1.57% (n = 389/24,782) failed one or more QC parameters (Figure 3). Among the 389 QC-failed isolates, taxonomy QC was the most frequently failed module (n = 334/389; 85.9%), followed by assembly QC (n = 52/389; 13.4%) and mapping QC (n = 36/389; 9.3%) (Figure 3). Single-module failures comprised 306 taxonomy-only, 31 mapping-only and 22 assembly-only failures. Of the 30 isolates failing multiple modules, 25 failed assembly and taxonomy QC, two failed assembly and mapping QC, and three failed all three modules.

**Figure 3.**
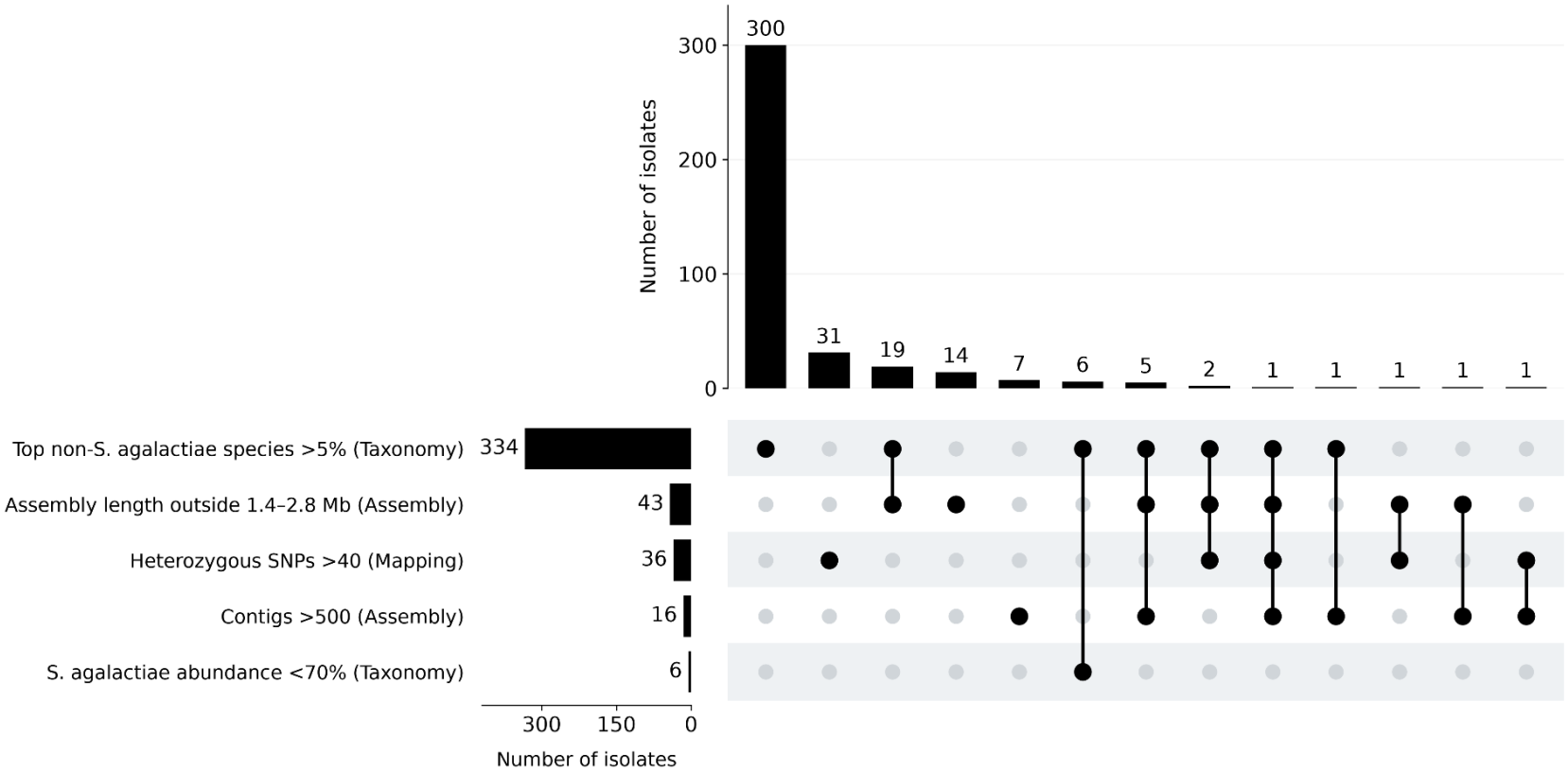
Summary of 389 QC-failed S. agalactiae isolates. The UpSet plot shows the number of isolates failing each QC parameter in rows and the number failing each combination of QC parameters in columns. A total of 435 QC parameter failures were recorded across 389 isolates. Among these, 90.5% (n = 352/389) failed one QC parameter and 9.5% (n = 37/389) failed two or more. The two isolates excluded at initial file validation are not included.

#### Serotyping

The serotype validation dataset comprised 2,139 isolates with accompanying phenotypic serotyping data available derived from the Netherlands Reference Laboratory for Bacterial Meningitis (Amsterdam UMC). Of these, 26 failed pipeline QC, leaving 2,113 QC-passed isolates. A further 79 isolates were excluded because their phenotypic serotype was non-typeable (n = 56), unavailable (n = 12), or recorded as Ic (n = 10) or I (n = 1), the resolution was not sufficient for comparison with the ten named capsular serotypes. Among the remaining isolates, four had genotypic calls classified as Unresolved and were excluded. This yielded 2,030 isolates with comparable phenotypic and genotypic serotypes. Agreement was observed for 1,873 isolates (92.3%), while 157 (7.7%) were discordant (Supplementary Material 1).

Serotype discordance was observed across all ten phenotypic serotypes, comprising 42 distinct discordant combinations. The most frequent discordance was between phenotypic serotype III and genotypic II (n = 13), followed by serotypes Ib and IV (n = 11), and III to Ia (n = 10). All other combinations were observed in fewer than 10 genomes each. In addition, discordant isolates were observed across 32 distinct STs, indicating that discrepancies were not restricted to a single lineage. The highest numbers of discordant isolates were found in ST1 (n = 26), followed by ST23 (n = 11) and ST196 (n = 11), while many STs were represented by only a single discordant isolate. Individual discordant serotype calls occurred across multiple STs rather than clustering within specific STs. For example, the III→II transition (n = 13) was found in ST28 but also observed in several other STs. Discordance was therefore observed across multiple lineages (Supplementary Material 1).

To further investigate the basis of phenotypic-genotypic serotype discrepancies, capsular polysaccharide synthesis (cps) locus coverage and mean read depth were examined for all 157 serotype-discordant isolates by mapping the raw reads onto the reference sequences of the *in silico* and phenotypic serotype individually. Of the 157 discordant isolates, 156 showed ≥90% coverage of the *in silico* serotype reference; the remaining one isolate had 88.84% coverage. Coverage had an IQR of 99.97-100.00%, and all 157 isolates had a mean depth of at least 25x against the *in silico* serotype reference, while significantly lower coverage was observed for the phenotypic serotype (mean 54.10%, median 52.74%, IQR 47.85-60.04; paired Student’s t-test, p = 2.07 × 10⁻¹⁰⁶).

#### Antimicrobial resistance (AMR) validation

Phenotypic antimicrobial susceptibility testing (AST) data were available for 914 isolates for concordance analysis of six antibiotics: erythromycin, clindamycin, tetracycline, chloramphenicol, gentamicin (high-level resistance) and levofloxacin.

Phenotypic resistance was interpreted using EUCAST clinical breakpoints (v15.0) for erythromycin, clindamycin, tetracycline and levofloxacin (34). Clindamycin resistance was assigned based on MIC (>0.5 mg/L) or a positive D-zone test. Chloramphenicol was interpreted using CLSI M100 (2024) criteria (35) (S ≤4 µg/mL, I = 8 µg/mL, R ≥16 µg/mL). High level gentamicin resistance (HLGR) was defined as MIC >128 mg/L (36). Where repeat MICs were available, the higher level of resistance was used for final interpretation. The GBS Typing Pipeline reports the presence or absence of known resistance determinants rather than categorical susceptibility calls. Presence of known resistance was therefore inferred as resistance (6,37) (Table 1) and compared with phenotypic categorical interpretations (S/I/R).

**Table 1.** Resistance determinants used for genotypic inference of antimicrobial resistance.

| **Antibiotic** | **Resistance determinant(s)** | **Genotypic inference** |
|---|---|---|
| Erythromycin | *ermA, ermB, ermT* | Resistant |
|  | *mefA, msrD* | Resistant |
| Clindamycin | *ermA, ermB, ermT* | Resistant |
| Tetracycline | *tetL, tetM, tetO, tetT* | Resistant |
| Chloramphenicol | *catQ* | Resistant |
| Gentamicin (HLGR) | *aac(6′)-Ie-aph(2″)* | Resistant |
| Levofloxacin | *gyrA* S81L; *parC* S79F/S79Y | Resistant |

Absence of listed resistance determinants was interpreted as genotypic susceptibility. Abbreviations: HLGR, high-level gentamicin resistance

Concordance between genotypic predictions and phenotypic AST was 90.5% for erythromycin (n = 827/914), 89.2% for clindamycin (n = 815/914), 99.1% for tetracycline (n = 906/914), 99.1% for chloramphenicol (n = 906/914), 99.0% for gentamicin (n = 905/914), and 91.5% for levofloxacin (n = 836/914) (Table 2).

**Table 2.** Concordance between in silico AMR predictions and phenotypic antimicrobial susceptibility testing.

| **Antibiotic** | **Total isolates** | **Concordant (%)** | **Discordant (%)** | **Major discrepancy** | **Very major discrepancy** |
|---|---|---|---|---|---|
| Erythromycin | 914 | 829 (90.7) | 85 (9.3) | 28 | 57 |
| Clindamycin | 914 | 817 (89.4) | 97 (10.6) | 80 | 17 |
| Tetracycline | 914 | 906 (99.1) | 8 (0.9) | 5 | 3 |
| Chloramphenicol | 914 | 906 (99.1) | 8 (0.9) | 4 | 3 |
| Gentamicin (HLGR) | 914 | 905 (99.0) | 9 (1.0) | 5 | 4 |
| Levofloxacin | 914 | 836 (91.5) | 78 (8.5) | 68 | 10 |

Genotype-phenotype discordances occurred across multiple sequence types. The largest numbers involved ST1 (n = 34/97, 35.1%) and ST19 (n = 25/97, 25.8%) for clindamycin, ST10 (n = 23/85, 27.1%) and ST23 (n = 19/85, 22.4%) for erythromycin, and ST17 (n = 29/78, 37.2%) and ST19 (n = 27/78, 34.6%) for levofloxacin. Denominators represent the total discordant isolates for each antibiotic. Fewer discordances occurred for the remaining antibiotics and were distributed across several STs, indicating that discordance was not confined to a single sequence type (Supplementary Material 2).

#### Surface protein gene distribution

Surface protein genes were variably distributed across the 24,393 QC-passed genomes. The serine-rich repeat gene *srr1* was the most prevalent (78.1%), followed by pilus island genes PI-1 (67.0%) and PI-2A1 (47.3%). Intermediate frequencies were observed for *rib* (31.4%), while other targets were less common, including PI-2B (24.6%), *alp1* (24.3%), *alpha* (23.1%), PI-2A2 (19.1%), *srr2* (17.3%), *alp2/3* (17.0%) and *hvgA* (16.6%) (Table 3).

**Table 3.**
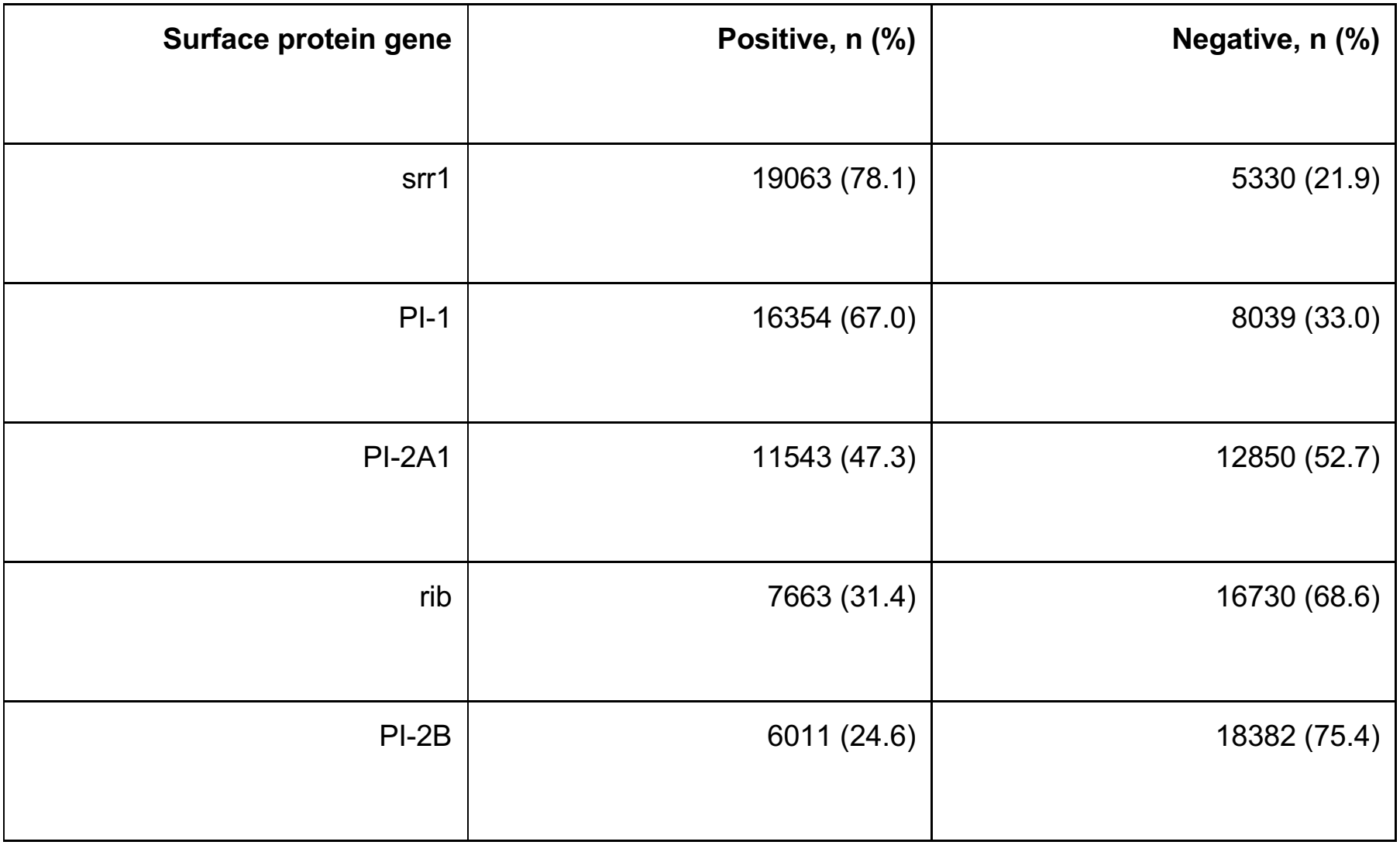
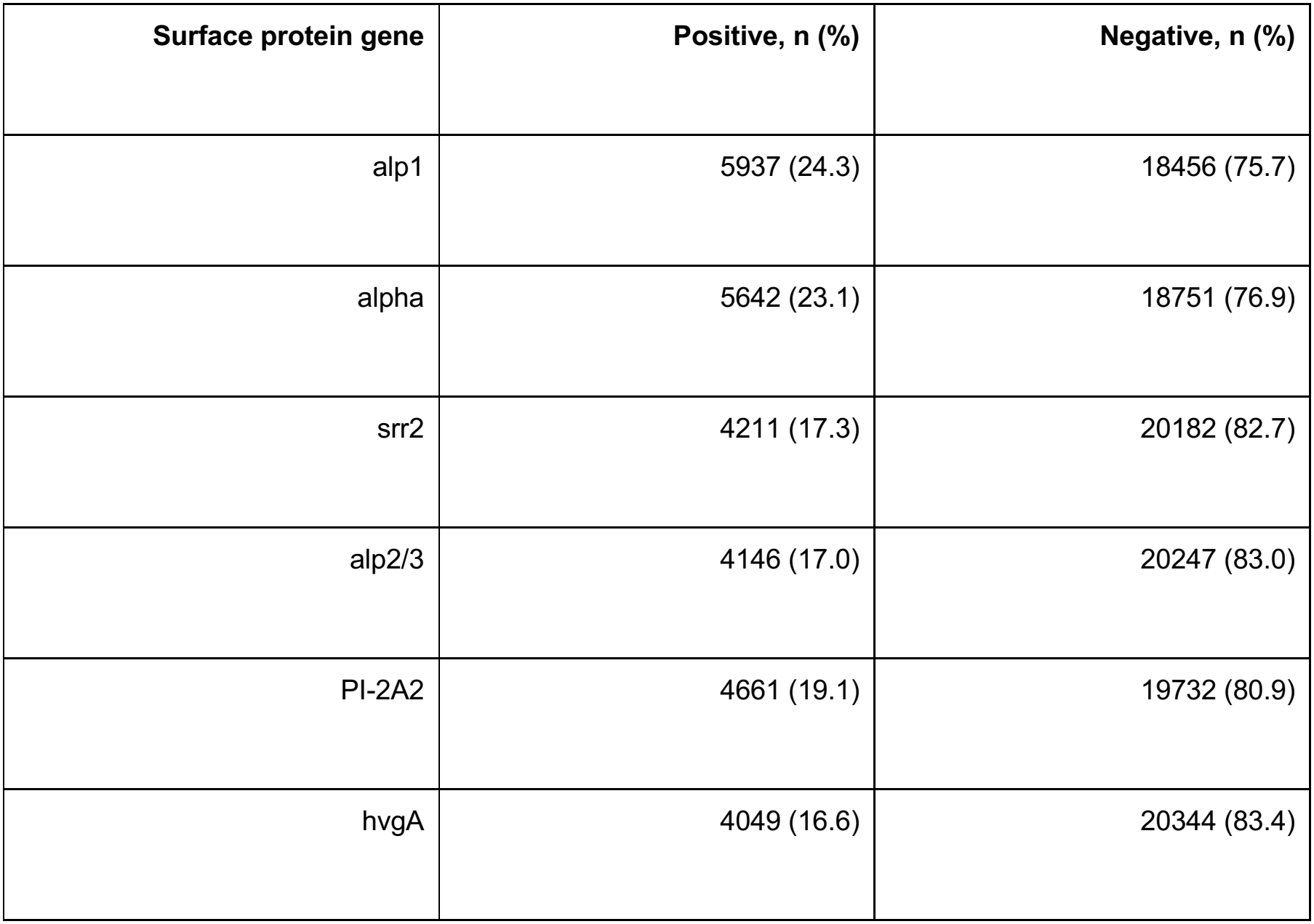
Distribution of surface protein genes among QC-passed genomes (n = 24,393).

| **Surface protein gene** | **Positive, n (%)** | **Negative, n (%)** |
|---|---|---|
| srr1 | 19063 (78.1) | 5330 (21.9) |
| PI-1 | 16354 (67.0) | 8039 (33.0) |
| PI-2A1 | 11543 (47.3) | 12850 (52.7) |
| rib | 7663 (31.4) | 16730 (68.6) |
| PI-2B | 6011 (24.6) | 18382 (75.4) |
| **Surface protein gene** | **Positive, n (%)** | **Negative, n (%)** |
| alp1 | 5937 (24.3) | 18456 (75.7) |
| alpha | 5642 (23.1) | 18751 (76.9) |
| srr2 | 4211 (17.3) | 20182 (82.7) |
| alp2/3 | 4146 (17.0) | 20247 (83.0) |
| PI-2A2 | 4661 (19.1) | 19732 (80.9) |
| hvgA | 4049 (16.6) | 20344 (83.4) |

Analysis by *in silico* serotype revealed distinct distributions. *srr1* was frequently detected (>90%) in serotypes Ia, Ib, V, VI, VII, VIII and IX, but less frequent in serotype III (37.6%). In contrast, *srr2* was most frequent in serotype III (58.3%), followed by serotype IV (20.7%). Pilus island genes showed structured distributions, with PI-1 common across most serotypes but less frequent in Ia (14.5%) and absent in IX; PI-2A1 frequent in serotypes Ia, Ib and V (78.4-88.5%); and PI-2B predominant in serotypes III, VII and VIII (61.6–98.5%). PI-2A2 was detected in 98.9% of serotype IX isolates and 60.7% of serotype VI isolates. Alpha protein family genes also varied by serotype, with *alp1* frequent in IV and Ia, *alp2/3* in VII and V, and *alpha* (*bca*) in Ib, VI and IX. The hypervirulence-associated adhesin gene *hvgA* was most frequent in serotype III (58.8%). Most isolates carried at least one surface protein gene, while two isolates showed no detectable surface protein targets. (Table 4)

**Table 4.** Distribution (%) of genes encoding the surface proteins by in silico serotype among 24,393 QC-passed Streptococcus agalactiae genomes.

| **In silico serotype** | **Total QC-passed isolates (N)** | **PI-1<br>% (n)** | **PI-2A1<br>% (n)** | **PI-2A2<br>% (n)** | **PI-2B<br>% (n)** | **alp1<br>% (n)** | **alp2/3<br>% (n)** | **alpha<br>% (n)** | **hvgA<br>% (n)** | **rib<br>% (n)** | **srr1<br>% (n)** | **srr2<br>% (n)** |
|---|---|---|---|---|---|---|---|---|---|---|---|---|
| II | 3353 | 60.2 (2019) | 46.2 (1550) | 29.4 (985) | 10.4 (349) | 5.7 (192) | 12.6 (423) | 48.1 (1614) | 0.8 (27) | 27.3 (916) | 80.9 (2712) | 0.6 (19) |
| III | 6590 | 90.0 (5931) | 2.7 (181) | 28.7 (1893) | 61.6 (4058) | 1.7 (114) | 3.1 (204) | 6.7 (444) | 58.8 (3873) | 86.7 (5711) | 37.6 (2478) | 58.3 (3844) |
| IV | 1451 | 82.8 (1201) | 1.9 (28) | 0.1 (2) | 32.7 (475) | 75.0 (1088) | 0.8 (11) | 18.4 (267) | 6.5 (94) | 6.1 (88) | 79.3 (1150) | 20.7 (300) |
| IX | 87 | 0.0 (0) | 1.1 (1) | 98.9 (86) | 0.0 (0) | 0.0 (0) | 0.0 (0) | 100.0 (87) | 0.0 (0) | 0.0 (0) | 100.0 (87) | 0.0 (0) |
| Ia | 5222 | 14.5 (757) | 78.4 (4092) | 7.1 (369) | 12.9 (676) | 72.2 (3772) | 9.0 (470) | 10.2 (534) | 0.3 (15) | 6.1 (319) | 99.1 (5175) | 0.2 (8) |
| Ib | 2406 | 90.3 (2172) | 88.5 (2130) | 3.5 (85) | 3.2 (76) | 1.7 (42) | 15.4 (371) | 76.6 (1842) | 0.2 (4) | 2.2 (52) | 94.4 (2271) | 0.0 (1) |
| V | 4405 | 80.9 (3564) | 78.5 (3457) | 21.0 (925) | 0.2 (8) | 13.3 (584) | 56.8 (2501) | 11.0 (483) | 0.2 (9) | 11.0 (483) | 98.9 (4357) | 0.1 (6) |
| VI | 473 | 86.9 (411) | 4.9 (23) | 60.7 (287) | 20.9 (99) | 16.9 (80) | 1.3 (6) | 71.5 (338) | 0.2 (1) | 2.7 (13) | 100.0 (473) | 0.0 (0) |
| VII | 135 | 97.8 (132) | 1.5 (2) | 2.2 (3) | 96.3 (130) | 2.2 (3) | 93.3 (126) | 1.5 (2) | 0.0 (0) | 2.2 (3) | 100.0 (135) | 0.0 (0) |
| VIII | 65 | 96.9 (63) | 0.0 (0) | 0.0 (0) | 98.5 (64) | 41.5 (27) | 24.6 (16) | 1.5 (1) | 0.0 (0) | 30.8 (20) | 100.0 (65) | 0.0 (0) |

## Discussion

This study reports the development and validation of the GBS Typing Pipeline for large-scale analysis of 24,784 *S. agalactiae* genomes. The results demonstrate that the pipeline can reproducibly apply consistent quality control and downstream *in silico* typing at scale, while supporting configurable thresholds for users’ needs. The pipeline reliably infers serotypes and antimicrobial resistance at high concordance with phenotypic results.

The observed discrepancies between phenotypic and genotypic serotype assignments may reflect biological or technical limitations of phenotypic serotyping, including weak or cross-reactive latex agglutination reactions, mixed or ambiguous *cps* signals, or sequence variation within cps loci that may affect capsule expression. Alternatively, discrepancies may arise from errors in data handling, including sample mislabelling, data linkage, or recording of phenotypic results.

Discordances in AMR validation may reflect limitations of inferring resistance from genetic determinant presence alone. Major discrepancies may arise from disrupted or poorly expressed resistance genes (38), while MIC variation around clinical breakpoints can produce susceptible interpretations despite presence of the gene, as reported for *ermA*-positive GBS (39). Consistent with this, 20 of the 28 erythromycin major discrepancies were *ermA*-positive isolates with an MIC of 0.25 mg/L (susceptible, ≤0.25 mg/L), at the breakpoint, on repeat testing after an initial result of 0.5 mg/L, and the remaining eight had MICs of 0.016 - 0.064 mg/L.

This explanation applied to few of the 80 clindamycin major discrepancies (S ≤0.5 mg/L; R >0.5 mg/L or D-zone positive): only nine had MICs at or near the breakpoint (two at 0.5 mg/L, seven at 0.25 mg/L), 71 had MICs of ≤0.125 mg/L, and none of the 72 isolates with a D-zone result was positive. Conversely, very major discrepancies may reflect resistance mechanisms not incorporated into the inference rules, including 23S rRNA substitutions such as A2058G and additional lincosamide-resistance determinants previously documented in other bacterial species (40,41). Similarly, levofloxacin resistance was inferred from three reported QRDR substitutions (GyrA S81L, ParC S79F and ParC S79Y), other *gyrA* and *parC* substitutions and combinations that may also contribute to fluoroquinolone resistance were not included in the inference rules (37,42). The present approach does not systematically assess resistance-gene functionality or expression, and detection of mutations within individual rRNA copies has not been validated. These mechanisms represent possible explanations of the observed discrepancies.

### Comparison with existing tools

Relative to existing GBS analysis tools, our pipeline incorporates several improvements. It provides an integrated tool for GBS *in silico* typing, with data QC to ensure high quality outputs. The pipeline exhibits strong scalability, with linear performance demonstrated across datasets of varying size. Its modular structure, inspired by the architecture of the GPS pipeline (16) by the Global Pneumococcal Sequencing (GPS) Project, enables adaptation to other bacterial species and facilitates the integration of additional modules as required. The GBS Typing Pipeline thus serves as a strong example of a modern, portable workflow designed for bacterial genomic epidemiology.

### Public health relevance

Accurate genomic typing has direct implications for public health and vaccine policy, particularly as GBS serotype distribution may change in response to vaccine pressure. In addition to capsular typing, the inclusion of surface protein typing enables monitoring of antigenic variation in alpha-like protein families, which are relevant to emerging protein-based vaccine candidates (43). The ability to capture resistance determinants at scale enhances surveillance for antimicrobial resistance and potential vaccine impact on antimicrobial resistance. Furthermore, the reproducibility and portability of the pipeline enable integration with national and international outbreak detection systems, thereby strengthening genomic surveillance capacity for GBS at different levels.

### Limitations

The pipeline only accepts short-read Illumina sequencing data as input, but not long-read or hybrid assemblies. However, long-read assemblies can be readily converted into FASTQ files using read simulation tools such as ART (44) and used as input for the GBS Typing Pipeline. In addition, the workflow does not include phylogenetic analysis, which limits its direct use for evolutionary or transmission inference. Future developments will focus on extending support for long-read sequencing data and implementing hybrid assembly strategies, thereby improving resolution in complex genomic regions. Integration of phylogenetic modules will provide direct insights into population structure and transmission dynamics. Finally, linkage of the pipeline to outbreak alert platforms will enable near real-time genomic epidemiology, maximising the public health impact of GBS genomic surveillance.

## Conclusion

High-quality genomic data on invasive GBS disease will be essential for surveillance and for monitoring vaccine impact. We developed and validated the GBS Typing Pipeline to infer public-health–relevant information from GBS genome data. The pipeline reduces technical barriers to implementation in public health and clinical laboratories, providing a reproducible and efficient framework for GBS genomic surveillance at a critical time as GBS vaccines near implementation.

## Supporting information

Supplementary Material 1: Serotype validation and pipeline outputs

Supplementary Material 2: AMR concordance analysis

Supplementary Material 3: Surface protein reference sequences

Supplementary Material 4: Juno accession list

## Supplementary information

Supplementary Material 1: Serotype validation and pipeline outputs. Pipeline typing results and concordance with phenotypic serotyping.

Supplementary Material 2: AMR concordance analysis. Phenotypic susceptibility results and concordance with genotypic resistance inferences across six antibiotics.

Supplementary Material 3: Surface protein reference sequences. Reference sequences, identifiers and functional annotations used for surface protein typing.

Supplementary Material 4: Juno accession list. Sequencing accession identifiers for isolates analysed in this study.

Supplementary Material 5: Figure S1. Species-level classification performance and taxonomy QC validation using Kraken2 and Bracken.

Supplementary Material 6: Figure S2. Distribution of Streptococcus agalactiae read abundance estimates from Kraken2 and Bracken, showing the 70% taxonomy QC threshold.

## Acknowledgements

We thank the Juno consortium for contributing isolates and genomic data used in this study, and all contributors who generated and shared sequencing data. We particularly thank the technicians of the Netherlands Reference Laboratory for Bacterial Meningitis for sample collection and phenotypic characterisation of the Group B Streptococcal isolates. We also thank the Department of Medical Microbiology, Division of Infection and Immunity, School of Medicine, Cardiff University, for providing phenotypic antimicrobial susceptibility testing data. We acknowledge the Parasites and Microbes (PaM) Informatics team at the Wellcome Sanger Institute for providing computational infrastructure and bioinformatics support. OpenAI Codex was used to assist with preparation of analysis scripts and tables, and document formatting. The authors reviewed and edited the AI-assisted material and take full responsibility for the content of the manuscript.

## Availability of data and materials

Sequencing data analysed in this study were obtained from the Juno project (https://www.gbsgen.net/), with accession numbers provided in Supplementary Material 4.

Project name: GBS Typing Pipeline

Project home page: https://github.com/monsterlizzie/gbs_typing_pipeline

Archived version: v2.0.1, https://doi.org/10.5281/zenodo.24803237

Operating systems: Linux and macOS

Programming languages: Nextflow (Groovy), Python and Bash

Requirements: Nextflow ≥25.04 Java and Docker or Singularity/Apptainer

Licence: GNU GPL v3.0

Restrictions on non-academic software use: None beyond the licence terms.

