## Supplementary Material 5: Figure S1 for "GBS Typing Pipeline: Scalable, Portable Genomic Analysis for *Streptococcus agalactiae* Surveillance"

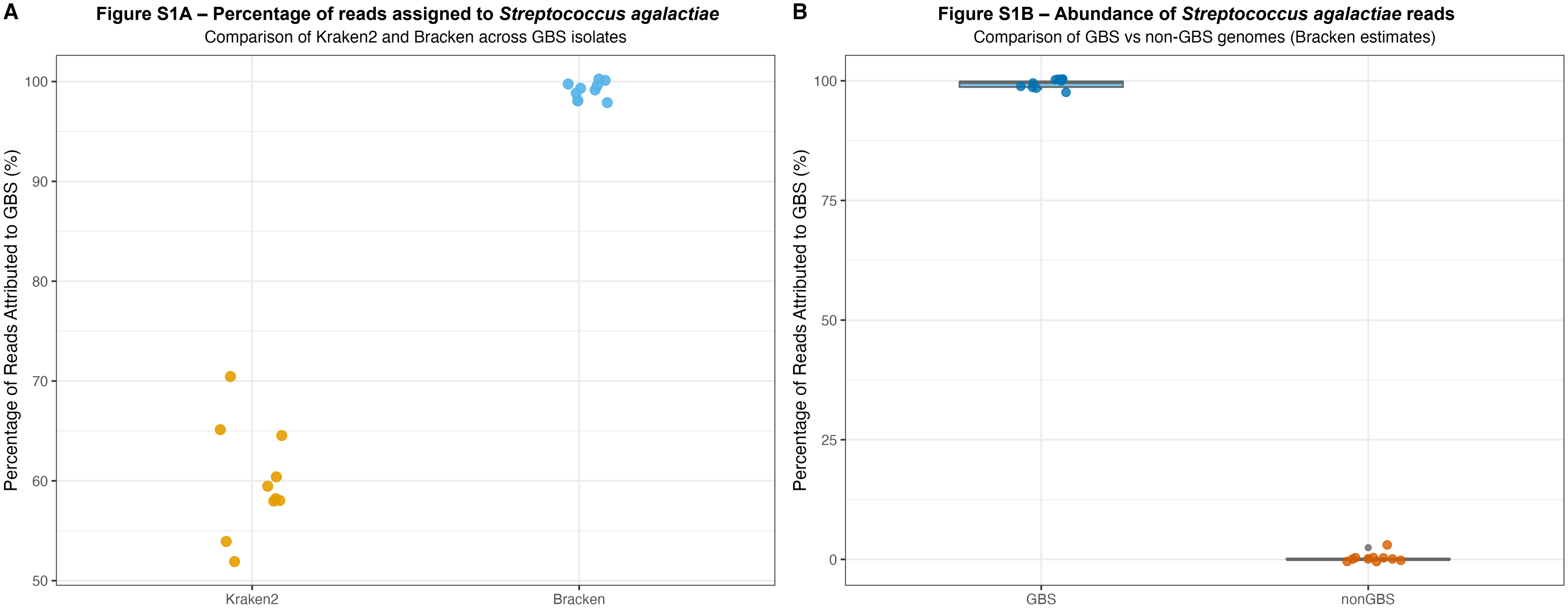


**Figure S1. Species-level classification performance and taxonomy QC validation** (A) Percentage of reads assigned to *Streptococcus agalactiae* by Kraken2 and Kraken2 + Bracken across representative GBS isolates, showing Bracken’s improved species-level assignment. (B) Ten GBS and ten non-GBS isolates were randomly selected to compare read abundance; GBS samples show consistently high *S. agalactiae* proportions, whereas non-GBS samples approach zero, demonstrating the pipeline’s strong discriminatory power for accurate species identification.
