## Supplementary Material 6: Figure S2 for "GBS Typing Pipeline: Scalable, Portable Genomic Analysis for *Streptococcus agalactiae* Surveillance"

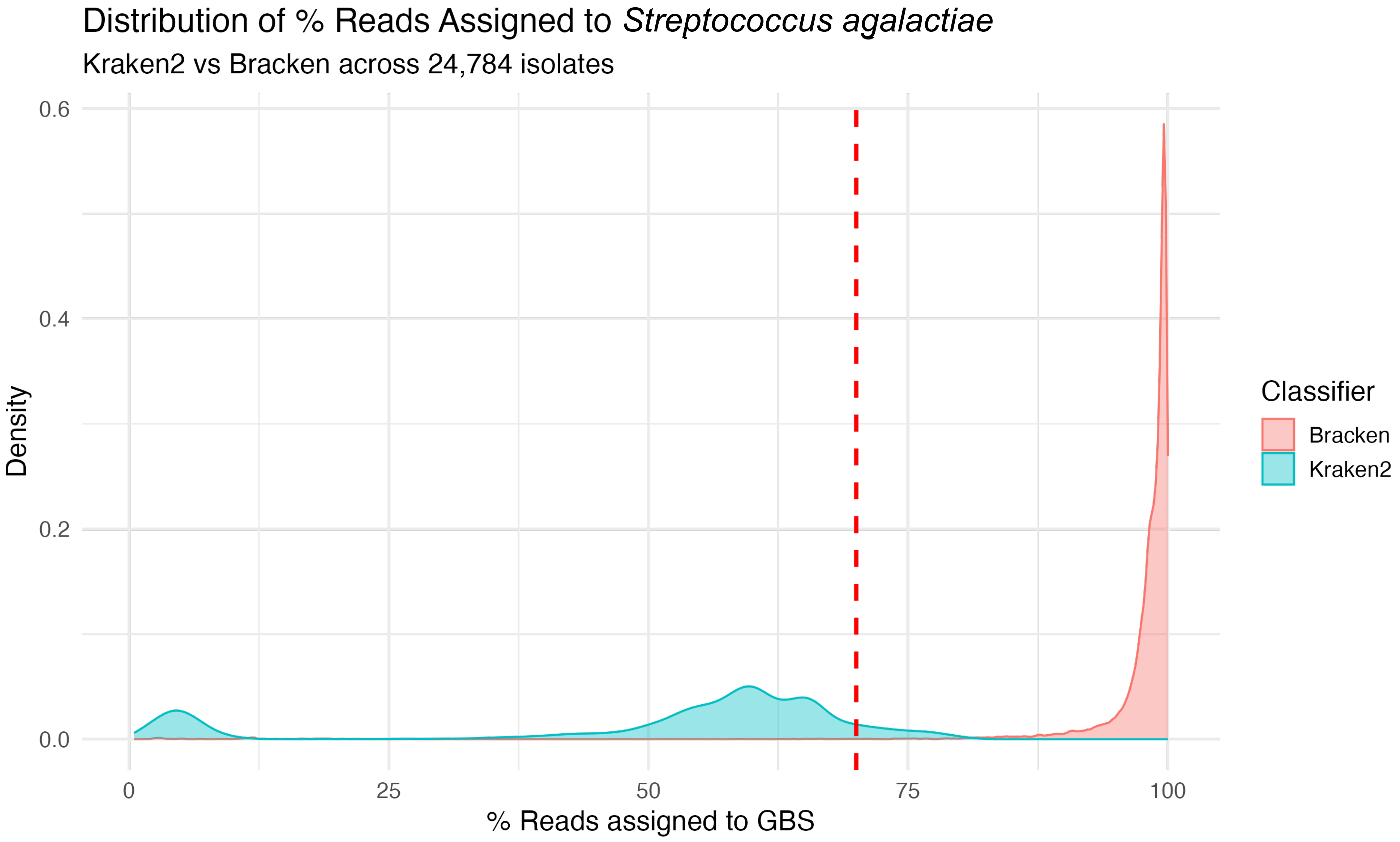



***Figure S2. Distribution of Streptococcus agalactiae read abundance estimates from Kraken2 and Bracken.*** Density plot showing the distribution of the percentage of reads assigned to *Streptococcus agalactiae* across 24,784 isolates, as estimated by Kraken2 and refined using Bracken. Curves represent kernel density estimates for each method. The vertical dashed red line indicates the selected taxonomic quality control threshold (70% *S. agalactiae* abundance). Both methods show a strong concentration of isolates with high *S. agalactiae* abundance (>90%), while a distinct low-abundance mode near zero corresponds to non-GBS or heavily contaminated samples. Isolates below the threshold display broader intermediate distributions consistent with mixed or borderline libraries, supporting the selected cutoff for taxonomic quality control.
